# MyoSeg: An automated framework for 3D segmentation and quantitative morphometric analysis of myotubes

**DOI:** 10.64898/2026.12.27.777001

**Authors:** Johannes Franz, Sandra J. van Krimpen, Sven Manse, Anne Gemmink, Chris Lewis, Harry R. Gosker, Ramon C.J. Langen, Kèvin Knoops

**Affiliations:** Microscopy Core Lab, Faculty of Health Medicine and Life Sciences, Maastricht University, The Netherlands; NUTRIM Institute for Nutrition and Translational Research in Metabolism, Maastricht University Medical Center+, Department of Respiratory Medicine, Maastricht, the Netherlands

**Author notes:** Corresponding author: Kèvin Knoops. Authors contributed equally (Johannes Franz, Sandra J. van Krimpen, Sven Manse).

**Keywords:** myotubes, AI assisted segmentation, fluorescence microscopy, live cell imaging, quantitative morphometric analysis, deep learning, skeletal muscle, myotube morphology

## Abstract

Quantitative assessment of myotube morphology is essential for *in vitro* model-based studies of skeletal muscle remodeling associated with metabolic or sarcopenic diseases. However, manual annotation is labor-intensive and susceptible to user-dependent variability and bias, while existing automated approaches are unable to capture three-dimensional morphology and only quantify limited characteristics of individual myotubes. Here, we developed MyoSeg, an automated deep-learning framework for three-dimensional myotube segmentation and analysis. MyoSeg integrates both cell and myonuclear segmentation to distinguish myotubes from myoblasts, and quantify diameter, length, volume and number of nuclei per myotube from fluorescence microscopy z-stacks. Model performance was evaluated against manual annotations of C2C12 myotubes following 3 days and 5 days of myogenic differentiation. Furthermore, MyoSeg detected morphological changes associated with progression of myogenic differentiation, including the expected increase in fusion index, myotube diameter, length and volume. Collectively, we demonstrate with MyoSeg the possibility of automated, multiparametric characterization of individual myotubes and detection of relevant morphological changes. By combining three-dimensional segmentation with extensive morphological analysis, MyoSeg provides a versatile framework for standardized and scalable analyses in *in vitro* skeletal muscle research.

**Author Summary:** Skeletal muscle plays an important role in movement and metabolism, and changes in muscle are associated with conditions such as metabolic diseases and (age-related) muscle loss. Researchers often study these changes using lab-grown muscle cells. However, measuring the size and shape of individual muscle cells is challenging, as manual measurements are time-consuming and can vary between researchers. Existing automated methods provide limited information because they do not fully capture the three-dimensional shape of muscle cells.

In this study, we developed MyoSeg, an AI-assisted computational tool that automatically identifies and measures individual muscle cells in three-dimensional microscopy images. By combining the identification of muscle cells and their nuclei, MyoSeg distinguishes mature muscle cells (myotubes) from their precursor cells. It then measures several characteristics of each myotube, including its diameter, length, volume and number of nuclei. We tested the tool using muscle cells at different stages of development and demonstrated that it could detect changes in cell structure associated with muscle development. Our approach provides researchers with a more comprehensive and consistent way to study muscle cell development and remodeling, potentially supporting future research into muscle-related diseases.

## 1. Introduction

Skeletal muscle plays a vital role in locomotion, metabolism, and overall physiological health. Understanding its structure and functionality is particularly relevant for investigating conditions such as muscular dystrophies, sarcopenia, and cachexia. *In vitro* models of skeletal muscle differentiation and muscle atrophy provide a controlled approach for studying myogenesis, disease mechanisms, and therapeutic interventions [1].

Myotubes, the *in vitro* analogues of muscle fibers, are elongated, multinucleated cells that are formed by fusion of myoblasts during myogenic differentiation. Quantification of myotube morphology provides important information on the extent and quality of myogenic differentiation and subsequent remodeling of muscle structure and function. For example, the fusion index (calculated as the number of nuclei in myotubes over the total number of nuclei of an image) can provide insight into myoblast fusion, whereas changes in diameter and volume can reflect hypertrophic or atrophic remodeling.

Accurate annotation and quantification of these morphological characteristics from microscopy images are therefore important for studying muscle formation and remodeling. Manual annotation of myotubes, however, is time-consuming, labor-intensive and susceptible to user bias, particularly when large numbers of images or multiple morphological parameters need to be analyzed. Myotubes can reach several millimeters in length, frequently extending beyond the field of view of a single image, and may branch or form protrusions in multiple directions. Moreover, in dense cultures, individual myotubes frequently touch and overlap, slowing down accurate manual annotation. From single 2D images, structures that overlap cannot readily be distinguished, making accurate annotation of individual myotubes near-impossible. Consequently, reliable quantification of complete myotube morphology requires both a sufficiently large field of view and 3D imaging.

Several computational tools have been developed to facilitate automated analysis of myotube cultures in two-dimensional (2D) images [2–6]. Some of these tools are specifically designed to determine the fusion index [5, 6]. To this end, a segmentation of nuclei is combined with either a semantic segmentation of the myotube area [5] or a classification of individual nuclei as located inside or outside myotubes [6]. In another approach, semantic segmentations of myotubes and nuclei were combined with skeletonization to identify myotube branches, which assisted human experimenters in measuring myotube diameter and the number of nuclei per myotube [4]. Instance segmentation of individual myotubes, which enables readouts per myotube, has been implemented semi-automatically, with myotubes separated interactively by the user [2]. It has also been implemented automatically for phase-contrast images, with myotube diameter as readout [3], and by applying a generalist segmentation network to 2D maximum-intensity projections of 3D scaffold cultures [7]. In 2D images, nuclei located above or below a myotube can be assigned to that myotube, which results in an overestimation of the fusion index [6]. More recently, 3D instance segmentation of myotubes has been achieved with a network trained on synthetic data, an approach motivated by the limited availability of annotated 3D images. This network was evaluated on the segmentation quality of sparsely annotated myotubes, whereas morphometric readouts were not part of the study [8]. Of note, most of these methods were demonstrated on fixed cells rather than living cells [2, 4–7]. However, fixation may introduce morphological artefacts and restrict the use of fluorescent probes that rely on cellular integrity or metabolic activity.

Here, we present MyoSeg, a segmentation and analysis framework designed for 3D image stacks of live myotube cultures acquired by spinning-disk confocal microscopy. MyoSeg builds on flow-based instance segmentation [9, 10]: a network predicts, for every voxel, its distance to the cell boundary and a vector pointing to an attractor inside its cell. Cellpose attractors are cell centers, which suits compact cells but not long myotubes [9]; Omnipose attractors are cell skeletons, which extend into thin protrusions where neighboring cells touch [10]. We therefore introduce displacement flows, which converge on compact regions deep inside each cell. MyoSeg segments every cell, i.e. myoblasts as well as myotubes, as a separate 3D instance, and assigns segmented nuclei to these cells. Based on these instances, MyoSeg quantifies myotube diameter, length and volume, the number of nuclei per cell and the fusion index of the population. The underlying network was trained on partially annotated volumes, and its performance was evaluated by comparison with both an annotated test volume as well as with measurements of two independent annotators. In addition, by testing its performance in a setting of myogenic differentiation, we demonstrate that by combining multiple morphological readouts within a single analysis framework, MyoSeg can be applied to investigate biologically relevant processes in a robust, reliable and scalable manner.

## 2. Materials & Methods

### 2.1 Cell culture

C2C12 murine myocytes were obtained from the American Type Culture Collection (CRL-1772; Manassas, VA, USA) and cultured at 37 °C with 5% CO2 in low glucose (1 g/L) Dulbecco’s Modified Eagle Medium (DMEM; 22320022; Gibco, Thermo Fisher Scientific, Waltham, MA, USA) supplemented with 50 U/mL penicillin, 50 µL/mL streptomycin (15140122; Gibco) and 10% fetal bovine serum (FBS; A5256701; Thermo Fisher Scientific). C2C12 myoblasts were seeded at 12.5×10^3^ cells/cm2 in Matrigel®-coated (1:50-diluted, >2h polymerization time; 356231; Corning, Corning, NY, USA) 4-well µ-Slides with ibiTreat surface modification (80426; ibidi, Gräfelfing, Germany). C2C12 myocytes were differentiated for 3 to 7 days in differentiation medium (DM) consisting of high glucose (4.5 g/L) DMEM supplemented with 50 U/mL penicillin, 50 µL/mL streptomycin and 0.5% heat-inactivated FBS once confluency was 80%.

### 2.2 Fluorescence staining

Cells were first stained with 1 µg/mL diluted Hoechst-34580 (63493; Merck) and 1 µM diluted Calcein-AM (C3099; Thermo Fisher Scientific) in DM for 15 minutes. Cells were then washed twice with HBSS and subsequently stained with 1:1000 diluted CellBrite and 1:1000 diluted CellBrite Enhancer (30108; Biotium, Fremont, CA, USA) in DM for 15 minutes. In addition, cells were stained with 25 nM tetramethylrhodamine, methyl ester (TMRM; T668; Thermo Fisher Scientific) for 15 minutes. Cells were then again washed twice with HBSS, replenished with DM, and imaged immediately.

### 2.3 Imaging conditions

#### 2.3.1 Acquisition

Live cells were imaged using the CorrSight spinning-disk confocal microscope (FEI, Eindhoven, the Netherlands) as indicated in Fig. 1. The microscope was equipped with a Toptica iChrome MLE LFA laser module (405, 488, 561 and 640nm), an Andromeda Yokogawa spinning disk module (DSU; Olympus, Zoeterwoude, The Netherlands), and a Hamamatsu 2k Flash 4V2plus camera (Hamamatsu Photonics, Hamamatsu City, Japan). Imaging was performed in the live-cell imaging mode using 4-well ibidi slides at 37 °C and 5% CO2. Imaging was performed with a 20x Zeiss air objective (NA = 0.8). We imaged mitochondria (TMRM: excitation 561 nm, emission filter 593/46 nm), nuclei (Hoechst: 405 nm, quad-band 446/523/600/677 nm), the cytoplasm (Calcein-AM: 488 nm, 514/30 nm), and cell membranes (CellBrite: 640 nm, 698/70 nm). Using a Marker scan, we acquired a number of large regions-of-interest (ROIs; ZYX 15 µm x 1.3 mm x 1.9 mm), each of which was imaged using a tiled acquisition-scheme with overlap between adjacent tiles (90 µm in y, 100 µm in x, corresponding to 274 and 307 pixels, or 22% and 18% of the tiles side-length, respectively). For each tile, auto-focusing was done based on the Calcein-AM channel. This was done by first finding the best location over 20 steps of 5µm and then fine-tuned by finding the best location over 15 steps of 300 nm. The pixel size was 325 × 325 nm (x, y) at 1656 × 1228 pixels, with 100 planes at a z step of 150 nm.

**Fig. 1:**
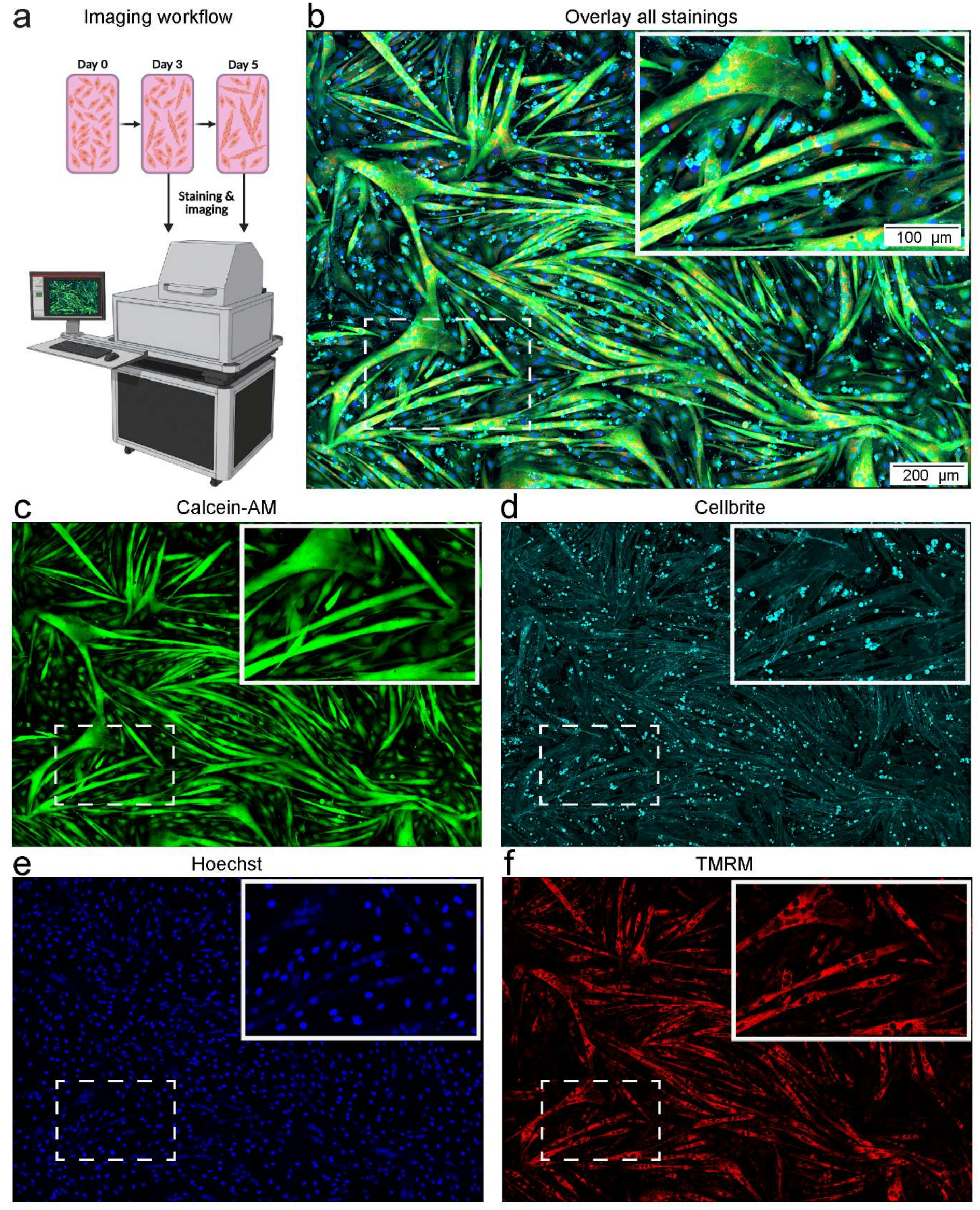
**Sample preparation and imaging workflow**. (a) C2C12 myoblasts were seeded in 4-well Ibidi µ-Slides and allowed to differentiate for 3 days, resulting in the gradual formation of myotubes. Cells were imaged using the CorrSight spinning-disk confocal microscope. (b) Fluorescent overlay of myocytes that were stained with Calcein-AM (green, c), CellBrite (cyan, d), Hoechst-34580 (blue, e) and TMRM (red, f) on day 3 of differentiation. The total lateral extent of the 4 × 4 mosaic scan is 1.3mm × 1.9mm.

#### 2.3.2 Deconvolution

Deconvolution was performed using Huygens Professional (Huygens compute engine 22.10.0p6, 64b; Scientific Volume Imaging B.V., Laapersveld 64, 1213 VB Hilversum, The Netherlands). Additional imaging parameters (not already specified in the imaging section above) were as follows: Embedding medium (Water, NA 1.338), Backprojected pinhole (200 nm), Emission wavelength (TMRM: 585 nm, Hoechst: 446 nm, Calcein-AM: 514 nm, CellBrite: 677 nm) and Pinhole spacing (2.650 µm). Images were deconvolved using Classic Maximum Likelihood Estimation (CMLE) with batch processing using a single NVIDIA GeForce RTX 3090 GPU. The background was estimated automatically on a per-image basis.

#### 2.3.3 Stitching

Stitching of the deconvolved mosaics was performed using a fully automatized Python-based pipeline, running at its core a macro using BigStitcher (version 2.2.1), which was run headless using pyimagej. The images were directly stitched to an isotropic pixel-size of 326nm. Pairwise shifts between the deconvolved tiles were calculated using the phase correlation method, and channels were grouped. Shifts referring to a pairwise correlation of less than 0.7 were removed before global optimization and stitching to .zarr archives.

### 2.4 Training data generation

Densely annotating cells in 3D is laborious, and touching or overlapping myotubes need particular care. In total, we annotated six volumes: four sparsely annotated volumes for training and two densely annotated volumes; one for validation and one for testing (Table S1). In the sparsely annotated volumes used for training, all myotubes, and a subset of the myoblasts, were delineated. All unannotated cells were excluded from training with an ignore mask (Fig. 2).

**Fig. 2:**
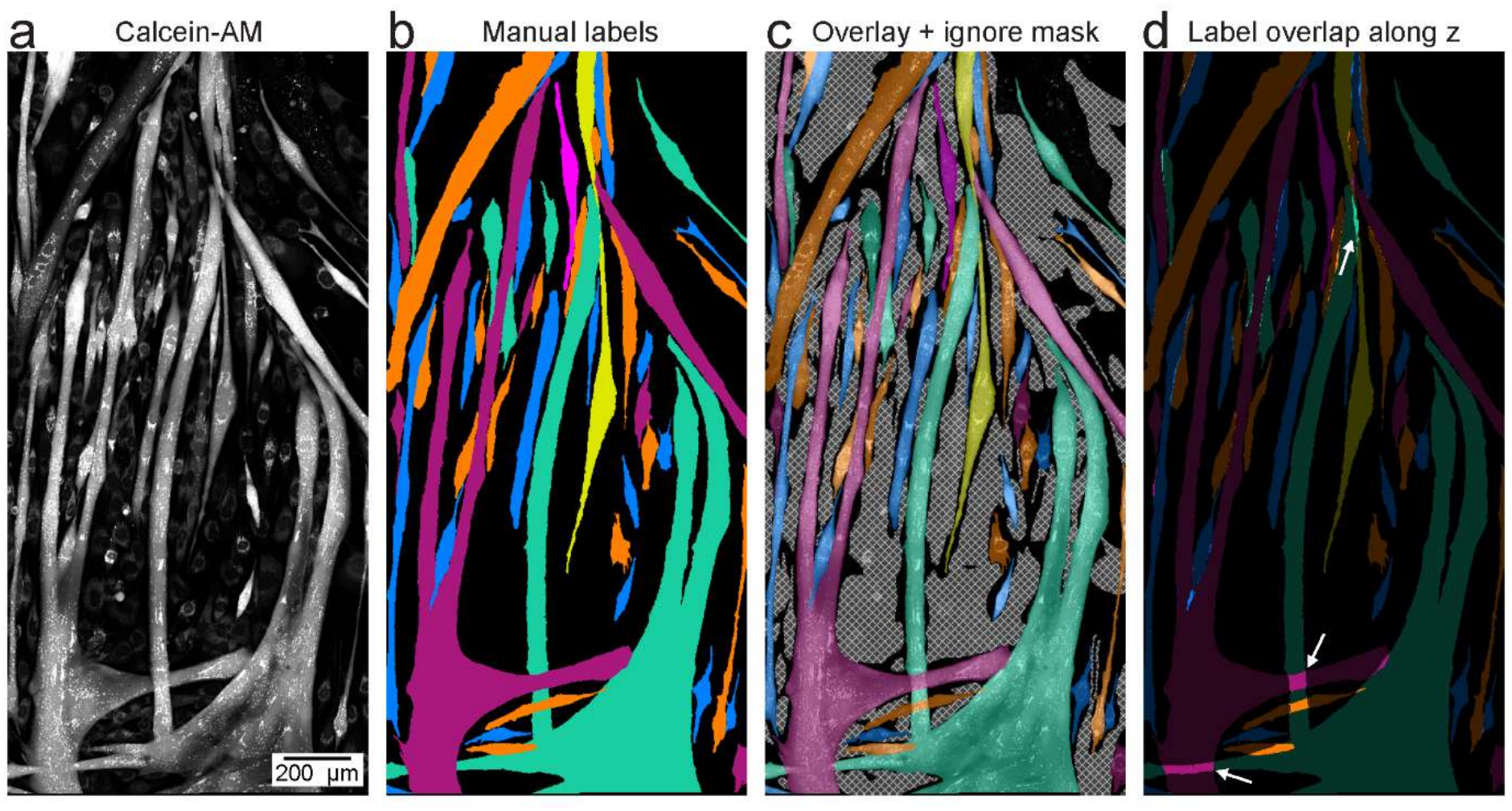
Training data generation for Omnipose. (a) Calcein-AM stain of a representative image of C2C12 myotubes used for data generation. Note that the image is shown with an optimized and overexposed contrast to emphasize small myocytes (which would otherwise appear very faint). (b) Manual instance segmentation labels of myotubes and myoblasts. (c) Manual segmentation labels overlayed on Calcein-AM stain. Areas that were not annotated are masked (cross-hatched regions) to be ignored during training. (d) Overlapping segmented regions along z-stacks are highlighted in bright colours (examples indicated by arrows). These regions represent rare occurrences and were therefore specifically selected for inclusion in the training dataset to ensure sufficient representation of these challenging cases during model training.

The training labels were created with a combination of approaches: bootstrapping from sparse annotations with a 3D nnU-Net [11], prompt-based segmentation with nnInteractive [12] in napari [13], interpolation between hand-drawn slices in ITK-SNAP [14], and extensive manual correction and post-processing (per object: removal of small objects, closing, hole filling). The Calcein-AM channel served to delineate the cells and the CellBrite channel to separate touching cells. In every training volume, all myotubes and a subset of myoblasts were annotated. All other cells were outlined with an ignore mask by hand on a maximum-intensity projection along z, and the outline was applied through all z planes of the 3D stack. Voxels inside this ignore mask received no loss (Section 2.5.2; 6–48% of the image area per volume), so that unannotated cells were not learned as background.

The volumes were resampled to a training grid of 0.3257 × 0.65 × 0.65 µm (z, y, x; images: cubic spline; labels and ignore masks: nearest neighbor), and objects smaller than 8000 voxels (≈ 1100 µm³) were removed. The volumes were cut into overlapping blocks spanning the full z extent and 320 × 320 voxels in-plane (step 160 voxels). In each training epoch, a patch (32 × 160 × 160 voxels; z, y, x) was cropped from a random position within each block, ensuring stratified sampling which covered the full extent of each training volume in every epoch. Blocks whose content was made up of more than 50% ignore mask, or without any label, were discarded, leaving 258 blocks with all four channels (Calcein-AM, CellBrite, Hoechst, TMRM).

### 2.5 Model creation and evaluation

#### 2.5.1 Displacement flows: the flow targets

Instead of Omnipose flows, the network was trained on displacement flows (Fig. S1). The displacement of a voxel is the vector from the voxel to the average end point of random walks that start at the voxel, last a fixed time and are reflected at the cell surface, including surfaces shared with touching cells. A surface influences this average only within about 2σ, where σ is the spread of the walks. Cells less than a few σ across therefore receive a single, point-like attractor near their center. In myotubes much longer than σ, the attractor is the central section of the center line, ending about 2σ before the tips of the tube and of its protrusions.Formally, let Ω be the set of voxels of one cell and ∂Ω its surface, which includes the contact surfaces with touching cells. For a voxel at position 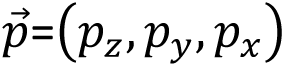 (in voxels of the training grid), let 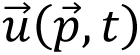 solve the diffusion equation with no flux through ∂Ω, started at each voxel’s own position:

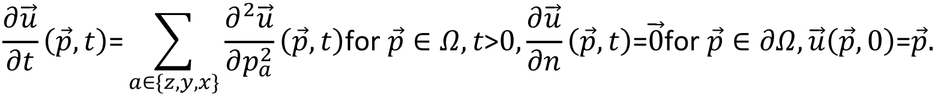

Here 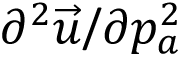 is the second derivative of 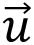 along axis a. On the voxel grid it compares the value at 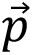 with the average of its two neighbours along that axis, so the equation lets each voxel’s value move toward the average of its neighbours. 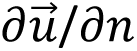 is the derivative perpendicular to the cell surface, so the condition says that nothing crosses the surface. We stop at *t*=*σ*^2^/2 with σ = 40 voxels, the spread of a random walk after time 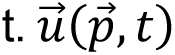 is then the average position reached by random walkers that start at 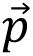 and are reflected at the cell surface. The displacement is 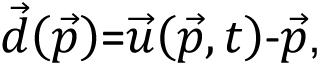 and the flow target is 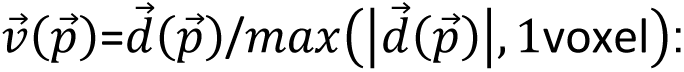 a unit vector everywhere except within one voxel of the point (or line) the vectors converge to. As in Omnipose, the target flow channels were 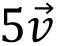 inside cells and 0 outside.

We solved the equation by explicit finite differences on the voxel grid, with flux only between neighboring voxels of the same cell, so that the walls to the background and to touching cells reflect. We used σ = 40 voxels on every axis of the training grid (13 µm in z, 26 µm in y and x), chosen such that small cells receive a single point-like attractor, while long myotubes receive a line attractor along their axis that does not extend into protrusions. The targets were computed once per training volume and then cut into the blocks. The second target was the Omnipose distance field [10], likewise precomputed per volume. Both predictions were combined in the read-out (Section 2.5.3).

#### 2.5.2 Omnipose model training

We trained the 3D Omnipose network [10], a residual U-Net, from scratch. All four channels (Calcein-AM, CellBrite, Hoechst, TMRM) were used as input, because it was not clear in advance which of them carry the most information. Their contributions were later examined, as shown in Table S2. The network predicts the three flow components and the distance. Each block was normalized per channel to its 0.01 and 99.99 percentiles.

In each epoch, one random patch of 32 × 160 × 160 voxels was cropped from each of the 258 blocks. Because the targets were precomputed, we used only geometric augmentations that transform a precomputed field exactly: random rotations about the z axis and flips along y and x applied to the flow vectors as well. Zoom was not used because displacement flows depend on cell size relative to σ. Intensities were augmented with the Omnipose intensity augmentations and with simulated stitching seams: an additive intensity step across a random plane, which in tiled mosaics often runs through large cells.

We used the Omnipose flow and distance loss terms [10], with voxels in the ignore mask excluded from every term and each term normalized by a running estimate of its magnitude. We added a rotation-consistency term: the batch was also passed through the network rotated by 90° in the y–x plane, the prediction was rotated back, and its mean squared difference from the main prediction was added to the loss. Without this term, the networks predicted flows with a preferred direction along an array axis in unannotated regions.

The network was trained with stochastic gradient descent (learning rate 0.01 after a 10-epoch linear warm-up, momentum 0.9, weight decay 10⁻⁵, effective batch size 8) in bfloat16 mixed precision for 4000 epochs and the final checkpoint was used. Training took 41 h on one NVIDIA GeForce RTX 4090 GPU.

#### 2.5.3 Inference and read-out

For a new volume, each channel was normalized to the 0.01 and 99.99 percentiles of the whole volume and resampled to the training grid. The network was applied in overlapping tiles (256 × 256 voxels in y and x, full z, 20% overlap) without test-time augmentation. The read-out turns the predicted distance and flows into labelled cells in three steps. First, voxels with a predicted distance above 3 formed the cell cores. Second, the cores were split with the Omnipose affinity graph [10], which links neighboring voxels whose flow paths point in similar directions; voxels with incomplete links were removed, and the connected components of the remaining voxels were the seeds. Third, the seeds were grown back into the foreground (predicted distance above −2) by a watershed on the predicted distance [15], and the labels were resampled to the native grid.

Volumes too large for a single pass were segmented in overlapping tiles (128 voxels of overlap) with the normalization of the whole volume. Objects of neighboring tiles were joined when they overlapped by more than 80% of the smaller object within the central part of the overlap, where both tiles segment reliably.

#### 2.5.4 Evaluation on the densely annotated test volume

We scored the segmentation of the test volume against its dense annotation, in which every cell is labelled (Section 2.4). The predicted labels were resampled to the grid of the annotation (nearest neighbor). Objects smaller than 10,000 voxels (about 345 µm³) were removed from both the annotation and the prediction, so that small debris counts neither as a cell nor as an error.

We matched annotated and predicted cells by their intersection over union (IoU): an annotated cell and a predicted object form a true positive (TP) if their IoU exceeds a threshold θ. For θ ≥ 0.5 such a match is unique, because an object can overlap more than half of its union with at most one other object. Unmatched annotated cells are false negatives (FN) and unmatched predicted objects false positives (FP). We report AP(θ) = TP / (TP + FP + FN) for θ = 0.50 to 1 which is referred to as average precision (AP) [9, 16] and Jaccard index [10].

#### 2.5.5 Segmentation of nuclei

Nuclei were segmented in the Hoechst channel with a 3D StarDist model [17]. StarDist describes each nucleus by its center and its distances to the boundary along fixed directions, which suits the roughly convex, often touching nuclei of our cultures. We trained it on a crop of volume 1 (Section 2.4; 21 µm × 810 µm × 1107 µm), in which all 463 nuclei were annotated with nnInteractive [12]. For training and prediction, images and labels were resampled to isotropic voxels of 0.75 µm. Each volume was segmented with StarDist’s default thresholds, and the labels were resampled back to the native grid. The same model was used for all datasets.

#### 2.5.6 Classification of myocytes

Nuclei were segmented from the Hoechst channel, using StarDist (Fig. 3a, Fig. S2a,d,g,j). Cells were segmented from all channels using Omnipose (Fig. 3b, Fig. S2b,e,h,k). Cells with one nucleus were classified as myoblasts and cells with more than one nucleus as myotubes (Fig. 3c-f, Fig. S2f,l).

**Fig. 3:**
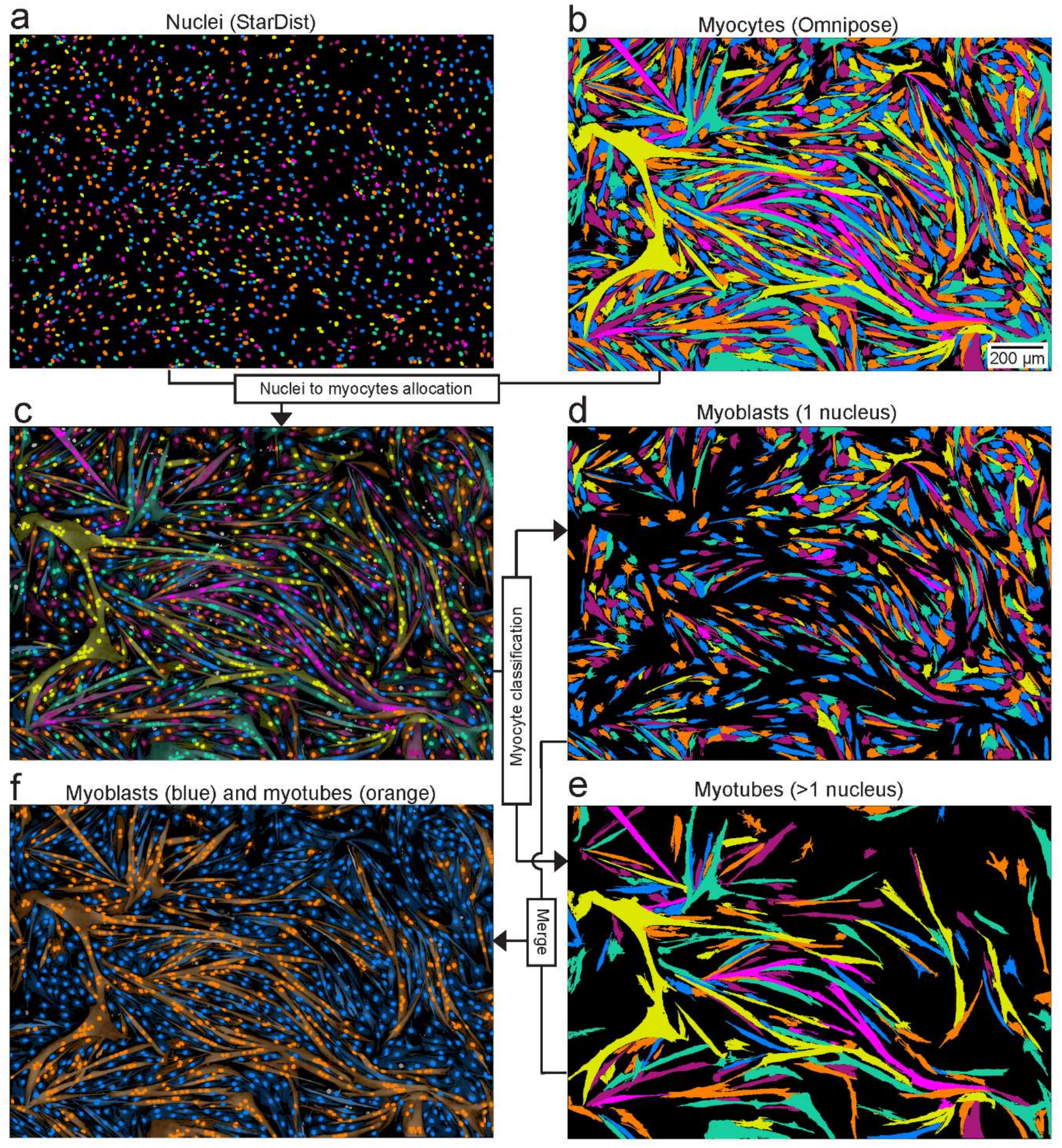
MyoSeg classification of myoblasts and myotubes on day 3 of differentiation. (a) Nuclei were segmented using StarDist based on Hoechst-34580 staining (Fig. 1e) and (b) myocytes were segmented based on all channels (Fig. 1c) using Omnipose. (c) Graphical illustration of the allocation process of nuclei (bright) to myocytes (dim). Nuclei that could not be assigned to a myocyte are colored grey. Myocytes with one nucleus were classified as myoblasts (d), whereas myocytes with more than one nucleus were classified as myotubes (e). (f) Final overlay of color-coded combination of myoblasts (blue) and myotubes (orange) with nuclei shown at a brighter intensity.

#### 2.5.7 Evaluation against manual annotations of metrics of interest

To compare the quantification with manual measurements, two annotators independently measured myotubes in WEBKNOSSOS (WK) [18] in one volume each after 3 and 5 days of differentiation (Fig. S3). To choose myotubes without bias, we drew 100 seed nuclei per volume from the StarDist segmentation (Fig. S3a). Nuclei smaller than 100 voxels were excluded as segmentation debris. The remaining nuclei were picked one at a time, with a probability proportional to their distance from the nearest nucleus already picked, and at least 100 µm apart, which spreads them over the volume. In a first round, each seed was shown as a single point; if it lay in a myotube, the annotator traced the center line of that myotube and marked all of its nuclei (Fig. S3b). In a second round, each traced center line was resampled to nodes 50 µm apart along its path. At each node, the annotator marked the diameter by placing two points on opposite edges of the myotube; the diameter is the distance between them (Fig. S3c). Where only one edge could be reached (e.g. at image borders or branch points), the distance from the node to that edge was doubled.

Each annotated myotube was matched to the predicted cell at the position of its seed nucleus; no myotubes were excluded. We compared the length (total and longest path of the traced center line), the number of nuclei, and the local diameter. The predicted local diameter is twice the distance to the cell edge in the same z-plane, at the point of the cell’s 2D center line nearest to the annotated node. This gave 46 and 42 annotated myotubes (both annotators pooled) and 609 and 848 diameter positions day 3 and 5 respectively.

### 2.6 Quantification of myogenesis and myotube-associated metrics

Myotube diameter was determined as the mean, over all skeleton points, of the widest in-plane cross-section of the myotube at that point. Myotube length was defined as the longest path along the 3D skeleton of the myotube, after spurious side branches were removed by iteratively keeping the longest paths between skeleton end points (at most five paths, each ≥ 16 µm). Fusion index was defined as the number of nuclei within myotubes over the total nuclei count of the image.

### 2.7 Statistics

Statistical analyses and visualization were performed using R Statistical Software (v4.5.2; R Core Team, 2025). Normality of data was assessed by visual inspection of Q–Q plots. Fusion index was calculated per mosaic, and diameter, length and volume were calculated for as average of all myotubes per mosaic. Data are presented as mean ± standard deviation (SD). Differences between days (day 3 vs. day 5) were assessed using Welch’s t-test and adjusted for multiple comparisons using the Benjamini–Hochberg procedure. Statistical significance was defined as *p* < 0.05.

## 3. Results

### 3.1 Assessment and validation of MyoSeg performance

Model performance was first quantified by calculating the overlap between ground truth (manual annotation) and model prediction (Fig. 4). At an IoU threshold of 0.5, MyoSeg achieved an overall average precision (AP) of 0.56, with higher segmentation performance for myotubes (AP = 0.67) than for myoblasts (AP = 0.59; Fig. 4d). Predictions that lie outside any annotated cell (48 of the 140 false positives) therefore counted only towards the AP for all myocytes, explaining why it is lower than both cell-type-specific values. In addition, to assess the contribution of each input channel, we evaluated the trained model with one of the four channels (Calcein-AM, CellBrite, Hoechst or TMRM) set to zero, without retraining, and computed the AP at an IoU threshold of 0.5 (Table S2). Setting the Calcein-AM channel to zero reduced the AP from 0.56 to 0.20 for all cells and from 0.59 to 0.16 for myoblasts, whereas the AP for myotubes only decreased from 0.67 to 0.61; with CellBrite, Hoechst or TMRM set to zero, the AP for all cells ranged from 0.50 to 0.55 (Table S2).

**Fig. 4:**
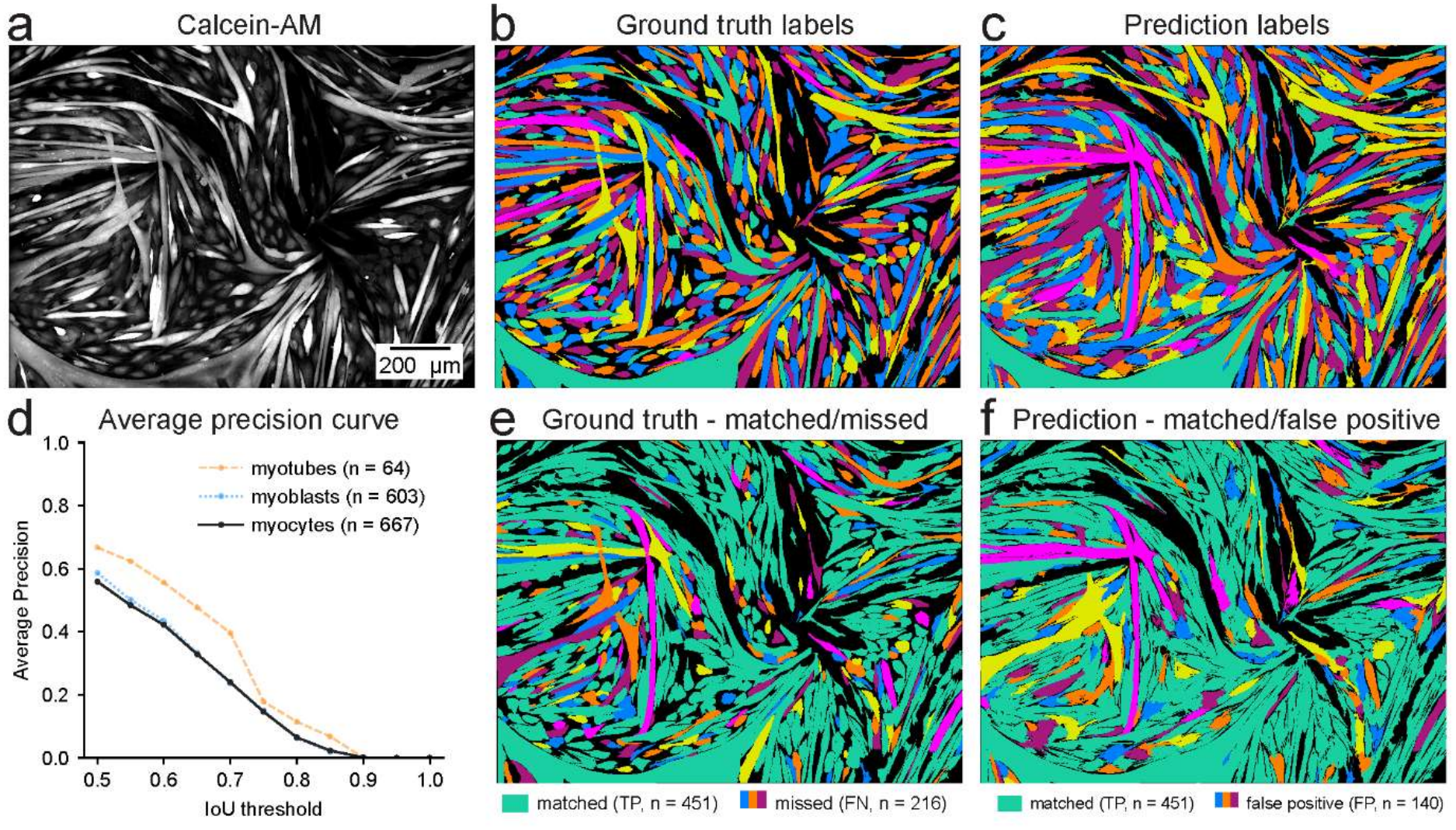
Quantification and visualization of model prediction performance. (a) Calcein-AM stain of C2C12 myotubes on day 3. (b) Ground truth labels of all myocytes manually segmented and (c) the prediction by MyoSeg labels. (d) Average precision curve of all myocytes (black line, n=667), and separately of both myoblasts (blue line, n=603) and myotubes (orange line, n=64). (e) Comparison between ground truth and prediction at IoU 0.5, matched myocytes in green (true positive), missed segmentations in various colors (false negative). (f) Comparison between prediction and ground truth at IoU 0.5, matched myocytes in green (true positive), incorrectly predicted myocytes in various colours (false positive). Scores per cell type use the same matches. Every annotated cell and every predicted object was given the cell type whose annotated mask (myotubes or myoblasts) covers more than half of it. Predicted objects covered by neither, such as debris or objects that straddle a myotube and a myoblast, count only in the score over all myocytes.

MyoSeg performance was further validated by comparing model performance to measurements performed by two independent annotators (Fig. 5). The accuracy of myotube diameter measurements obtained with MyoSeg was determined by comparing them to manually measured myotube diameters in the same images (Fig. S3c). Myotube diameter as measured by MyoSeg correlated significantly to WK annotation for both day 3 (Fig. 5a) and day 5 (Fig. 5j) myotubes (R=0.86, *p* < 0.001 and R=0.75, *p* < 0.001, respectively). Disagreement between MyoSeg and any individual annotators was similar to disagreement between annotators on days 3 and 5 (Fig. 5d & 5m).

**Fig. 5:**
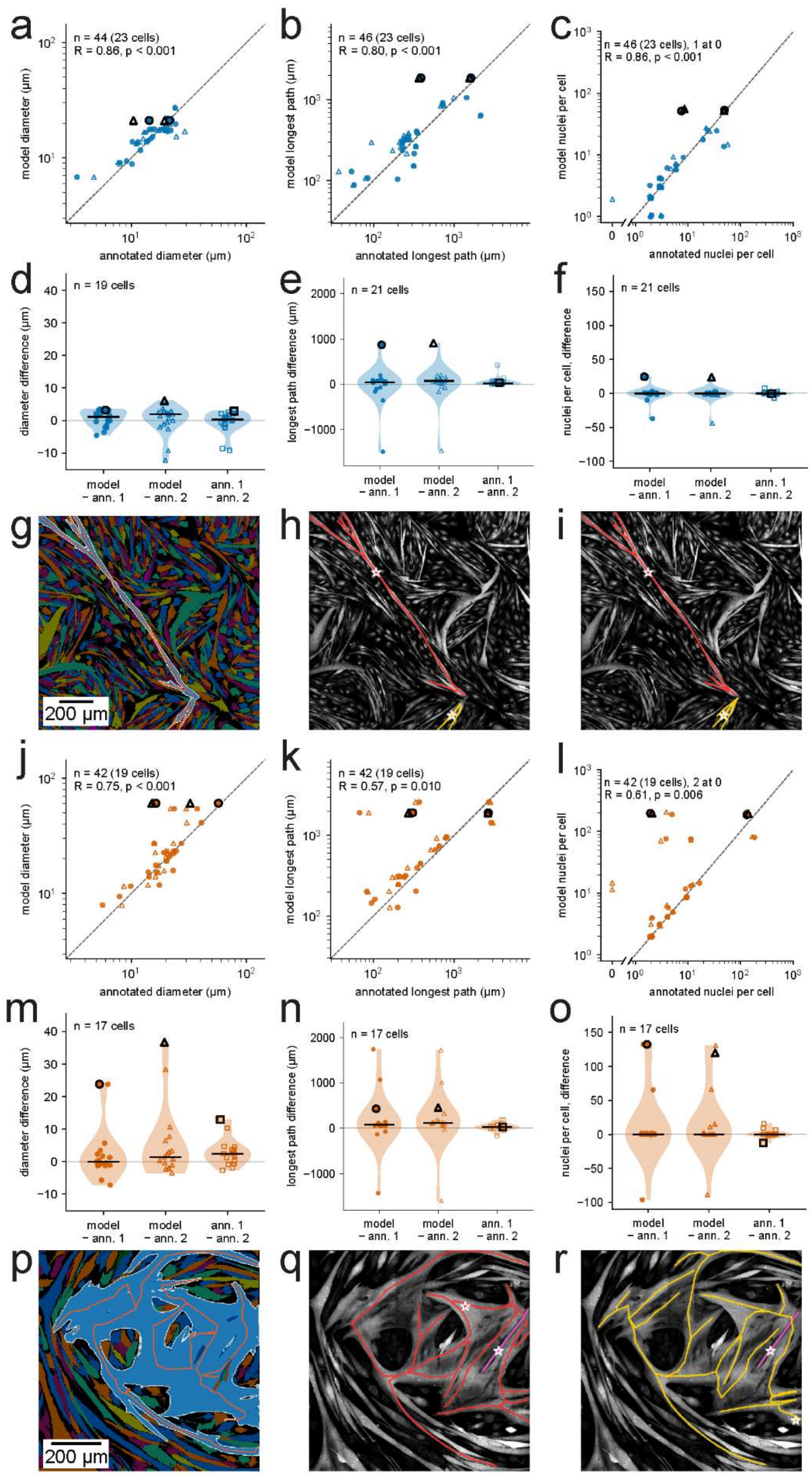
**Manual validation using webKnossos**. Myotubes were imaged on day 3 and 5 and manually annotated by 2 independent annotators in WEBKNOSSOS (WK) as well as automatically segmented using MyoSeg. (a-c) Scatter plots showing WK vs. MyoSeg on day 3 for (a) diameter, (b) length and (c) nuclei count, and (d-f) violin plots showing differences between MyoSeg and 2 annotators on day 3 for (d) diameter (e) length and (f) nuclei count. (g-i) Example of outlier case (bold in a-f) as segmented by (g) MyoSeg, (h) annotator 1 and (i) annotator 2. (j-l) Scatter plots showing WK vs. MyoSeg on day 5 for (j) diameter, (k) length and (l) nuclei count, and (m-o) violin plots showing differences between MyoSeg and 2 annotators on day 5 for (m) diameter (n) length and (o) nuclei count. (p-r) Example of outlier case (bold in j-o) as segmented by (p) MyoSeg, (q) annotator 1 and (r) annotator 2. (a-c & j-l) n indicates number of skeletons of both annotators combined. ‘cells’ indicates the number of unique inferred labels which provides the degrees of freedom for the *p*-value. (d-f & m-o) n refers to the number of unique inferred labels which were matched with both a skeleton for annotator 1 and a skeleton for annotator 2.

Next, the accuracy of myotube length measurements obtained with MyoSeg was determined by comparing them to manually measured myotube lengths in the same images (Fig. S3b). Myotube lengths measured by MyoSeg correlated significantly to lengths measured by WK annotation for both day 3 (R=0.80, *p* < 0.001, Fig. 5b) and day 5 (R=0.57, *p* = 0.010, Fig. 5k). Although inter-annotator variation displayed less variation than comparisons between MyoSeg and individual annotators (Fig. 5e & 5n), there is a strong correlation between the values of the annotators and the model (Fig. 5b & 5k). The few outliers, observed more frequently at day 5, were primarily caused by inaccurate merging of relatively small and large myotubes (Fig. 5g-i, 5p-r), resulting in discrepancies between manual annotations of a small myotube and the MyoSeg annotation of the ‘corresponding’ merged myotube.

Lastly, the accuracy of MyoSeg measurements of number of nuclei per myotube was determined by comparing them to manually counted nuclei in the same images (Fig. S3b). Nuclear count per myotube as measured by MyoSeg correlated significantly to nuclear counts as measured by WK annotation for both day 3 (R=0.86, *p* < 0.001, Fig. 5c) and day 5 (R=0.61, *p* = 0.006, Fig. 5l). A similar pattern and cause of discrepancies between annotators and MyoSeg was identified as for myotube length (Fig. 5f & 5o).

Collectively, these findings demonstrate the potential of MyoSeg to automate manual measurements of individual myotubes, achieving a high level of correlation between model- and annotator-derived quantifications for the investigated metrics.

### 3.2 Proof-of-principle testing of MyoSeg performance

As myocytes are expected to fuse and increase in size during differentiation, MyoSeg’s capability to detect these structural differences as increases in number of nuclei per myotube, mean myotube diameter, length, and volume on day 3 versus day 5 of differentiation was assessed (Fig. 6a, Table S3). As expected, the mean fusion index per mosaic significantly increased from 0.64 ± 0.09 on day 3 to 0.85 ± 0.04 on day 5 (*p* < 0.001, Fig. 6b). Correspondingly, a higher proportion of myocytes had only 1 nucleus on day 3 compared to day 5 (Fig. 6c) and the average number of nuclei per myotube increased from 5 ± 0.4 on day 3 to 10 ± 2 on day 5 (*p* < 0.001). Next, average myotube diameter per mosaic significantly increased from 13.4 ± 0.7 µm on day 3 to 14.4 ± 0.8 µm on day 5 (*p* < 0.01, Fig. 6d). The average myotube length increased from 266 ± 17 µm to 317 ± 27 µm (*p* < 0.001, Fig. 6e) and average myotube volume per mosaic increased accordingly from 29.0 × 10^3^ ± 2.5 × 10^3^ µm^3^ on day 3 to 72.1 × 10^3^ ± 18.7 × 10^3^ µm^3^ on day 5 (*p* < 0.001, Fig. 6f). Overall, these results demonstrate that MyoSeg enables quantification of multiple metrics to reflect morphological changes during myogenic differentiation.

**Fig. 6:**
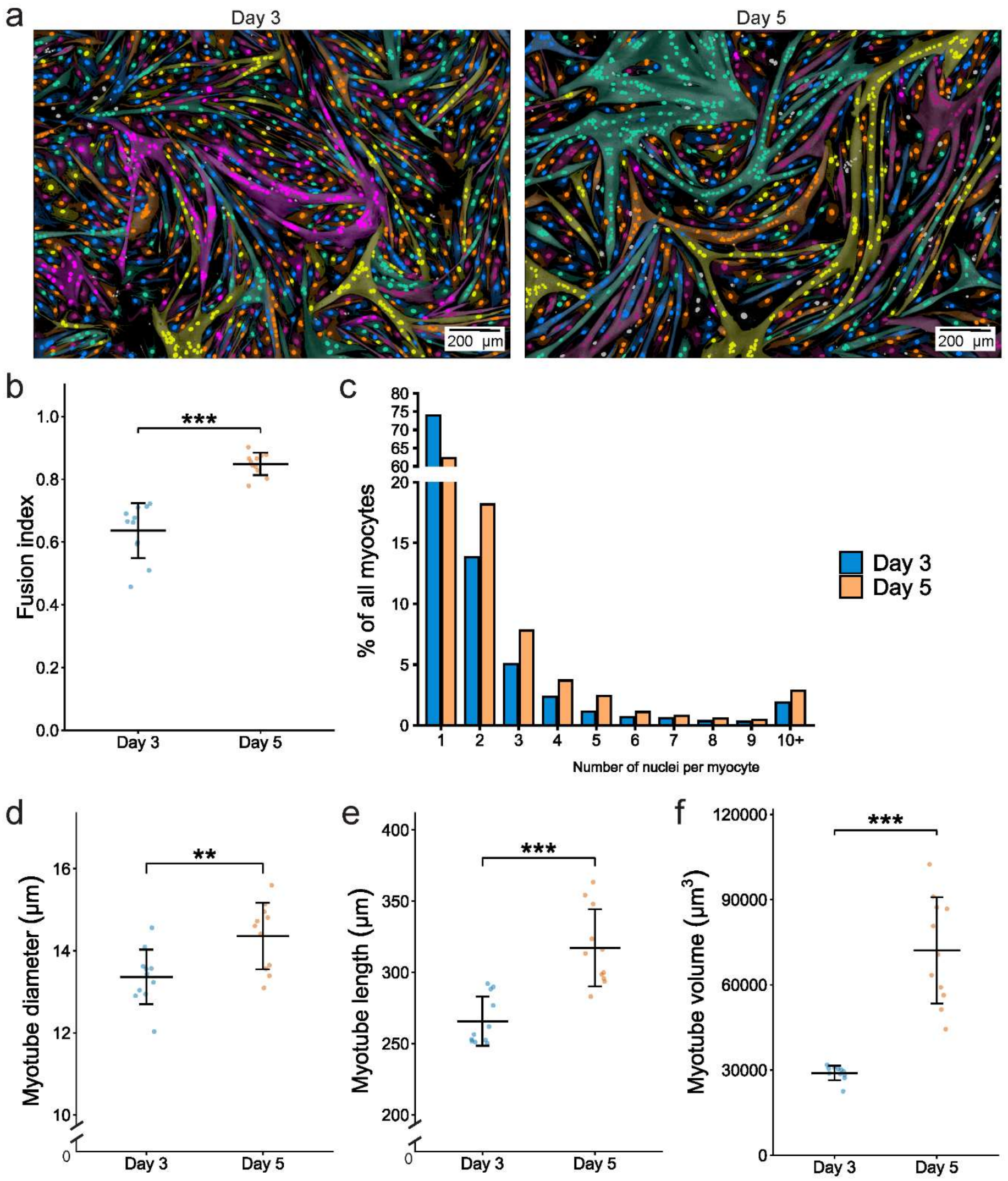
MyoSeg-based segmentation distinguishes between myocytes differentiated for 3 or 5 days. Differentiated myocytes were imaged across 11 different mosaic images per day and segmented by MyoSeg. (a) Representative segmented images of myocytes on day 3 and day 5 of differentiation. (b) Fusion index as calculated by the number of nuclei within myotubes divided by the total number of nuclei per mosaic image. (c) Distribution of the number of nuclei per myocyte segmented by MyoSeg on day 3 (n=7619 of which 1989 myotubes) and day 5 (n=3363 of which 1269 myotubes), shown as the proportion of myocytes containing each number of nuclei. For each mosaic, (d) myotube diameter (µm), (e) myotube length (defined as longest possible path, µm), and (f) myotube volume (µm^3^) are shown. Each dot represents an individual mosaic. Horizontal bars indicate the mean, and error bars represent standard deviation (SD). Statistical differences between day 3 and 5 were assessed using Welch’s t-test. **: *p*< 0.01; ***: *p* < 0.001.

## Discussion

In this work, we developed MyoSeg, a novel AI-assisted segmentation model capable of reliably annotating myotube structures and performing quantitative morphological measurements. MyoSeg demonstrated good agreement with manual segmentation of myotubes and assessment of myotube diameter, length and number of nuclei across different stages of C2C12 myotube differentiation. Importantly, MyoSeg detected relevant morphological differences associated with progression of myogenic differentiation, including significant increases in fusion index and myotube diameter, length and volume. Collectively, these findings demonstrate the versatility of MyoSeg as a reliable tool for the assessment of myotube morphology.

MyoSeg was specifically developed for three-dimensional images acquired as z-stacks, enabling the assessment of myotube characteristics beyond the conventional xy-plane. This is particularly relevant when morphological dimensions respond differently to experimental settings. While previous approaches have primarily focused on the quantification of a limited number of morphological characteristics such as fusion index, MyoSeg integrates three-dimensional segmentation with the simultaneous quantification of multiple morphological parameters, such as myotube diameter across the entire cell, myotube length and volume, and number of nuclei per myotube. This enables the assessment of relationships between these different parameters at the individual myotube level. For example, combining myotube volume and nuclei count could provide insight into changes in the average myonuclear domain during myogenic differentiation or myotube remodeling.

MyoSeg supports a broad range of applications in *in vitro* skeletal muscle research. In addition to studying myogenic differentiation and fusion, the platform could be used to quantify morphological changes associated with atrophy and hypertrophy, including disease-relevant phenotypes such as muscle wasting in cachexia and sarcopenia. Importantly, the automated workflow allows standardized analysis of large imaging datasets with limited user intervention, allowing for higher-throughput experimental designs, screening approaches, and comparisons across multiple experimental conditions while omitting user-dependent variability. Beyond morphological characterization, the ability of MyoSeg to quantify individual myotube volumes may be relevant for the assessment of intracellular processes related to myocyte size. For example, Ahmadian et al. [19] demonstrated that mitochondrial characteristics were strongly influenced by myotube size, highlighting the importance of accounting for myotube volume when assessing mitochondrial parameters. Combining MyoSeg-derived three-dimensional myotube masks with additional fluorescent markers could therefore facilitate the automated assessment of mitochondrial characteristics and other intracellular features at the individual myotube level. Future validation in additional human myogenic models, including primary and patient-derived muscle cells, could enable the study of donor- and disease-specific phenotypes in a more physiologically and clinically relevant context. Beyond the application to myogenic cell cultures, our implementation allows for the use of sparse training-data which accelerates its application to complex 3D tissues such as skeletal muscle.

Despite MyoSeg’s reliable performance, several limitations of the model should be addressed. First, C2C12 myotube complexity increased during differentiation, with cultures beyond day 5 displaying complex, highly branched and overlapping myotube structures. Although specific care was taken to include and add overlapping structures to training (Fig. 2), this specific feature remained challenging and resulted in merged myotubes in a several instances (Fig. 5). We are currently developing a manual post-processing tool to inspect and correct these cases to improve performance. Second, although skeletonization enables straightforward quantification of cell length, the resulting skeleton does not always accurately represent the myotube centerline, particularly for large, non-tubular myotubes. Irregularities in cell shape can introduce loops or side branches, leading to overestimation of length and potentially to underestimation of average diameter. Although skeleton filtering reduced these effects, further refinement of the approach could improve measurement accuracy. In addition, morphology-derived outcome measures are susceptible to imaging-related bias, as long myotubes are more likely to extend beyond the field of view. This may bias measurements toward shorter myotubes, leading to underestimation of myotube length, volume and nuclei count. Mosaic imaging can reduce imaging-related bias by increasing the captured field size (Fig. S4), although some bias may remain unless entire cultures are imaged. Furthermore, as MyoSeg was developed and validated using C2C12 myotubes as a well characterized and readily available cell model, its generalizability to other muscle cell models remains to be established. Differences in myotube morphology may influence segmentation performance and could require additional model training or optimization. Finally, while the use of displacement flows, as an alternative to distance-based-flows resulted in a reliable segmentation, the relative advantages between these and other representation, both as a primary target used during read-out, as well as an auxiliary target remain unclear and are an area of active research [10, 20–22].

Future work should focus on further improving segmentation performance in highly complex or overlapping myotube cultures, training the model on additional species of muscle cells, and expanding compatibility with more accessible imaging techniques, such as brightfield microscopy. The extensible framework of MyoSeg also provides opportunities to incorporate additional functional and intracellular readouts through new staining channels and analysis pipelines, such as for mitochondrial networks analysis. Overall, MyoSeg provides a robust and versatile platform for AI-assisted assessment of myotube morphology, reducing the need for labor-intensive manual annotation while enabling standardized, reproducible, and scalable phenotyping. Together, these characteristics support MyoSeg’s broader application in skeletal muscle research and high-content phenotyping studies.

## Supplemental information

**Supplemental Figures**

**Suppl. Fig. 1:**
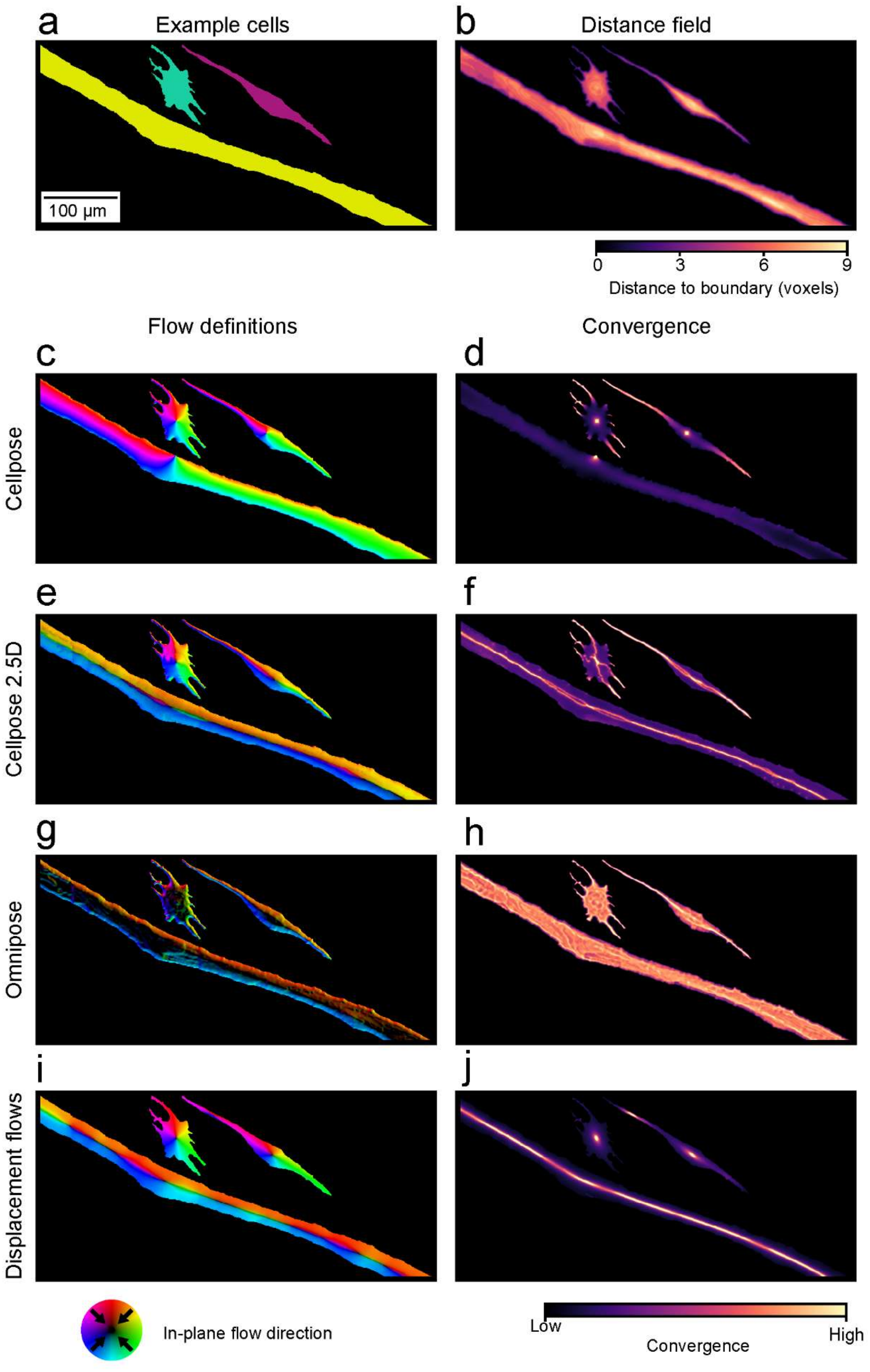
Flow definitions and their attractors. Three flow representations from the literature (panels c-h) are compared with displacement flows (panel i, j) to show their relative advantages and disadvantages. The cells were chosen from training volume 3 (6 days of differentiation, Table S1) to show the flow definitions on typical cell morphologies and montaged together for display (a, b): a long myotube that extends beyond the field of view (FOV) (yellow), an elongated myoblast with a narrow waist (pink), and a small myoblast with thin protrusions (green). Cellpose flows (c, d) are constructed in 2D images as the gradient of heat diffusing from the centroid of each cell [9]. In the case of curved morphologies where the centroid falls outside of a cell, the location in the cell that is nearest to the centroid is chosen instead. For large cells these flows become non-local because their point of anchor can lie outside the FOV of the network. Because these flows are defined in 2D, c and d were constructed from the projection of the cells along the z-axis. For inference on 3D images, Cellpose uses its 2D network to predict the flows in all planes of the three orthoplanes (xy, xz, and yz). In postprocessing, Cellpose then constructs 2.5D flows (e, f) as the sum of these 2D flows. Here, e and f were computed from the labels and were therefore not limited by the FOV of a network. Note that these combined flows are not usually used as the target for training, neither in 2D nor in 3D. Omnipose flows (g, h) are the gradient of the distance to the cell boundary, so their attractor is the medial surface of the cell. For both Cellpose and Omnipose, the attractors of the small cells reach into their protrusions (d, f, h). In the case of confluent cells with numerous filopodia, these attractors reach the cell surface where neighboring cells touch and could increase the risk of merge-errors. In addition, in these flat cells, most positions within a cell are closer to its bottom or top surface than to its side, so the Omnipose flows point mostly along z: their small in-plane component changes direction from voxel to voxel (g), and the medial surface becomes an extended sheet that spans almost the whole cell (h). Displacement flows (i, j) point from each voxel to the mean end point of random walks with spread σ that start at the voxel and are reflected at the cell surface. The reflection pushes the mean end point toward the inside of the cell, so the vector points inwards. While far-away surfaces have little effect, the walks in small cells are restricted in all directions and the vectors therefore converge on one point near their center, not including protrusions (green cell in j). In a myotube much longer than σ, voxels in the middle of the tube point to its center line, whereas voxels within about 2σ of a tip point back along the tube, so the vectors converge on the central section of the center line (j). In a cell with a narrow waist, this region of convergence can split into two separate zones (pink cell in j). A read-out that follows the flows to their end points and groups voxels by attractor would split such a cell. The present read-out (Omnipose affinity read-out) instead links neighboring voxels whose short flow paths point in similar directions. Voxel size: 0.33 µm in z, 0.65 µm in y and x. (a) Instance labels. (b) Distance to the cell boundary in voxels, maximum projection along z. (c) 2D Cellpose flows computed on the z-projection of the cells. (e, g, i) Flows averaged along z. Color shows the direction of the in-plane component at full brightness (color wheel: the color of a flow pointing in the direction of each arrow). (d, f, h, j) Convergence of the flows: the negative divergence, smoothed with a Gaussian of 1 voxel, maximum projection along z (d: computed in 2D). The color scale runs from zero to the 99.5th percentile within all cells of the region (d: within the three shown cells), separately for each flow type; the convergence is shown for illustration only and is not used in the post-processing, which uses the predicted distance and flows. σ = 40 voxels (13 µm in z, 26 µm in y and x).

**Suppl. Fig. 2:**
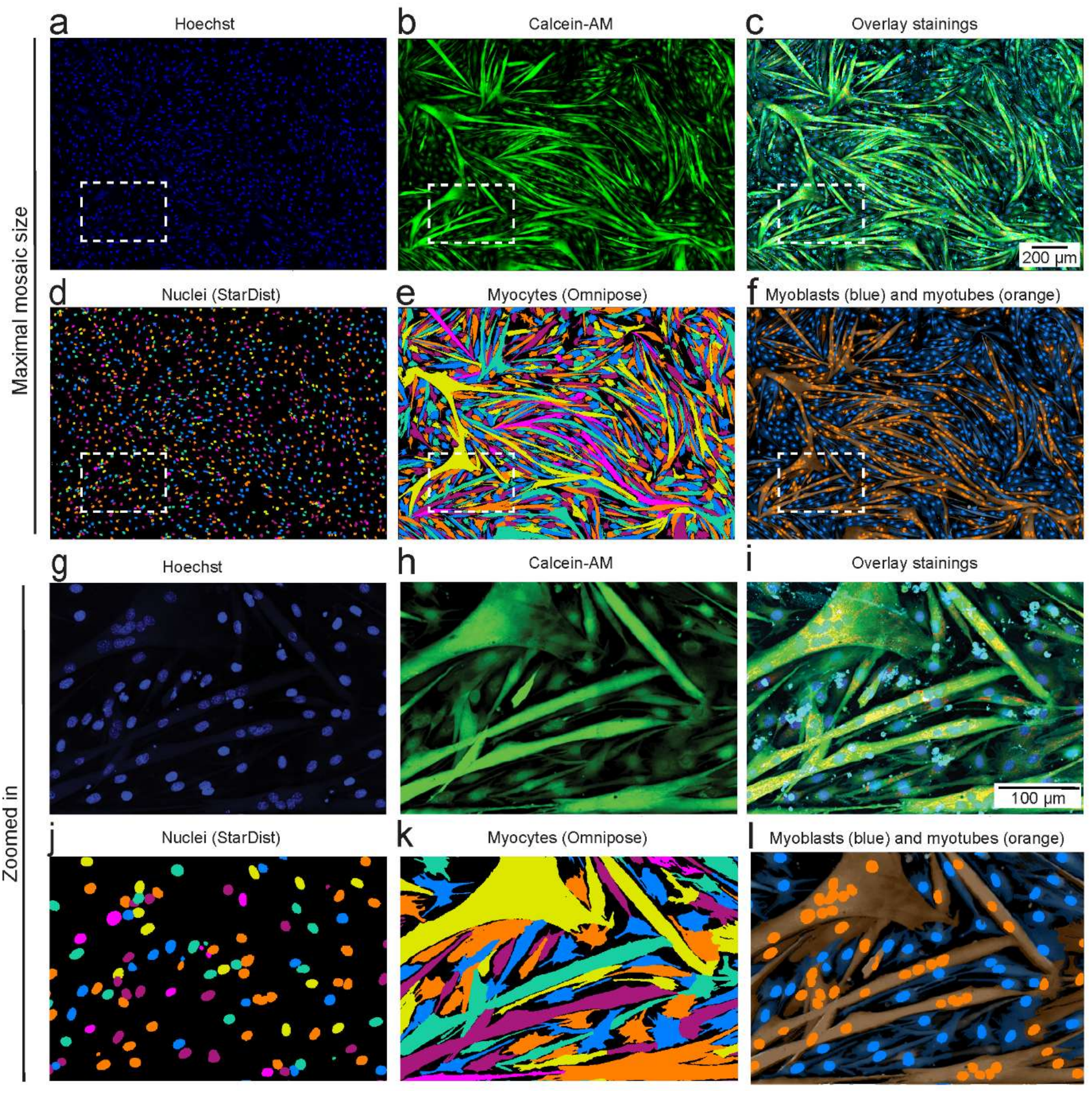
Detailed example of MyoSeg-based segmentation of myoblasts and myotubes. Images and zoomed-in images (area indicated by dashed white box in a-f) of (a and g) Hoechst-34580, (b and h) Calcein-AM and (c and i) overlayed stains of the reference image of day 3 differentiated C2C12 myocytes. (d and j) Nuclei were segmented using StarDist based on Hoechst-34580 staining and (e and k) myocytes were segmented based on all fluorescent channels using Omnipose. (f and l) Final overlay of myoblasts (blue) and myotubes (orange) combined.

**Suppl. Fig. 3:**
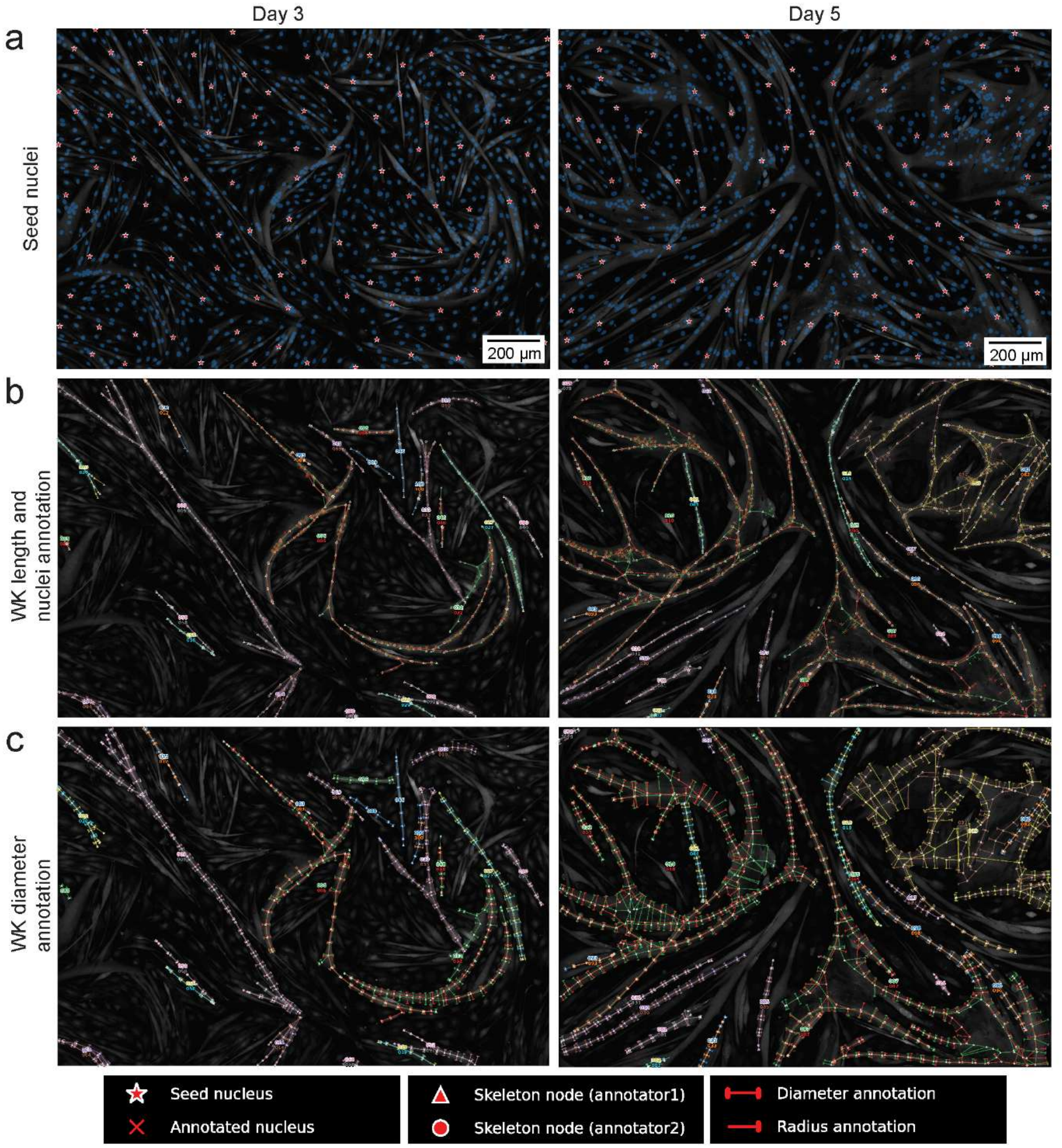
WEBKNOSSOS (WK) annotations by two independent annotators on day 3 (left) and day 5 (right) images. (a) Seed nuclei (indicated by red stars) serving as indicators of myocytes to be annotated. (b) WK-based length and nuclei annotation of the identified myotubes by two annotators. (c) WK-based diameter annotation of the identified myotubes by two annotators.

**Suppl. Fig. 4:**
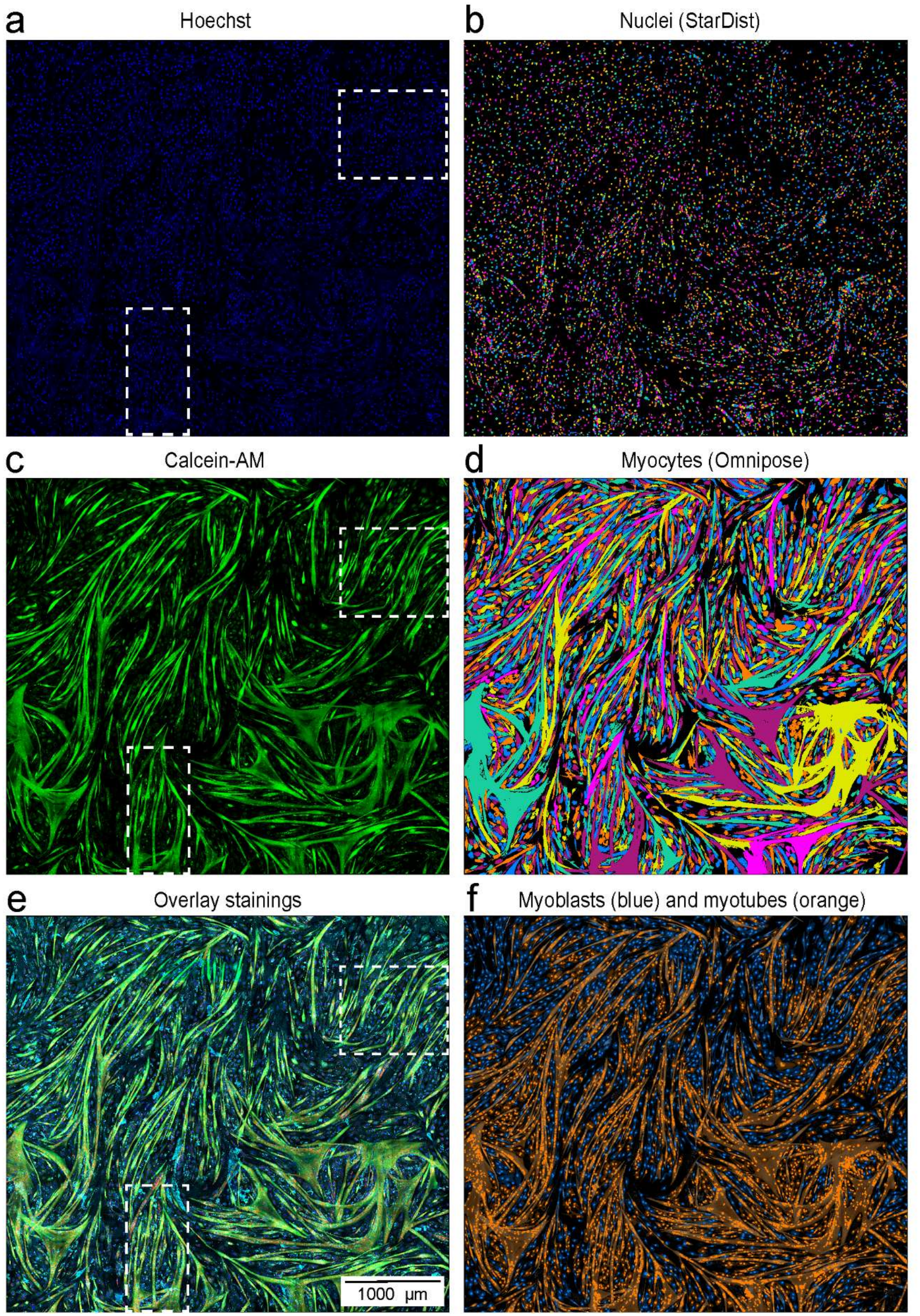
Example of MyoSeg segmentation on a large view image (4140 x 3702 μm). Example of MyoSeg segmentation of myoblasts and myotubes on day 6 of differentiation imaged as a 12 × 9 mosaic (a) Hoechst-34580 staining of nuclei, (b) Nuclei were segmented using StarDist based on Hoechst staining. (c) Calcein-AM staining. (d) Myocytes were segmented based on all stainings using Omnipose. (e) Combined stains of the reference image of day 6 differentiated C2C12 myocytes. (f) Final overlay of myoblasts (blue) and myotubes (orange) combined. The areas outlined with dashed boxes were used as training data.

## Supplemental Tables

**Suppl. Table 1:** Training, validation and test volumes.

| **Volume** | **Goal** | **Days of differentiation** | **Experiment** | **Source image (uncropped mosaic size)** | **(Cropped) Field of view (z × y × x** µm**)** |
|---|---|---|---|---|---|
| 1 | Training | 3 | 1 | M1 (4 × 4) | 64 × 3586 × 4868 voxels<br>(21 × 1168 × 1585) |
| 2<sup>a</sup> | Training | 6 | 2 | M2 (12 × 9) | 65 × 3600 × 1750 voxels<br>(21 × 1172 × 570) |
| 3 | Training | 6 | 2 | M2 (12 × 9) | 70 × 2500 × 3100 voxels<br>(23 × 814 × 1010) |
| 4<sup>b</sup> | Training | 7 | 3 | M3 (Single tile) | 46 × 1228 × 1656 voxels<br>(15 × 400 × 539) |
| 5 | Validation | 3 | 1 | M4 (4 × 4) | 64 × 1250 × 2000 voxels<br>(21 × 407 × 651) |
| 6 | Testing | 3 | 1 | M5 (4 × 4) | 64 × 3592 × 4872 voxels<br>(21 × 1170 × 1587) |

Notes: <sup>a</sup>Shown in Figure 2. <sup>b</sup>Included as an example of highly confluent and overlapping myotubes.

**Suppl. Table 2:**
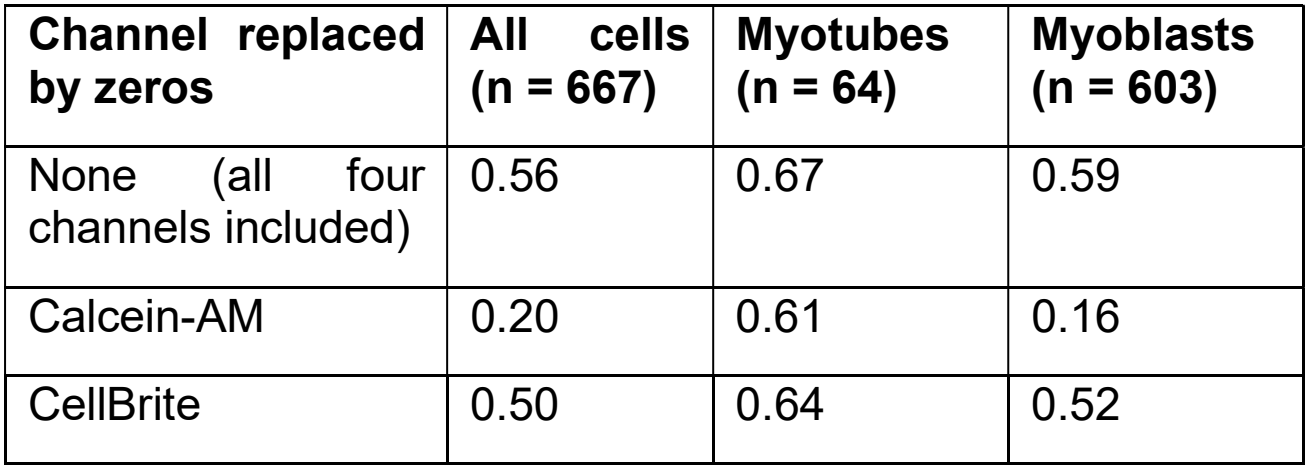
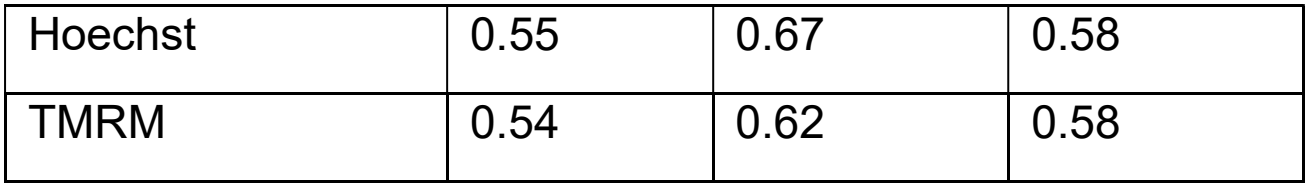
Effect of zeroing individual channels on the Average Precision.

**Suppl. Table 3:** Day 3 versus day 5 outcomes per mosaic.

| **Day** | **Mosaic** | **Number of myotubes** | **Number of nuclei in mosaic** | **Number of nuclei within myotubes** | **Fusion index** | **Average volume (µm<sup>3</sup>)** | **Average length (µm)** | **Average diameter (µm)** |
|---|---|---|---|---|---|---|---|---|
| 3 | A | 162 | 1422 | 650 | 0.46 | 22492 | 277 | 12.0 |
|  | B | 135 | 1334 | 680 | 0.51 | 30995 | 288 | 14.1 |
|  | C | 167 | 1401 | 831 | 0.59 | 30400 | 290 | 13.4 |
|  | D | 188 | 1526 | 1016 | 0.67 | 31781 | 251 | 12.9 |
|  | E | 189 | 1389 | 959 | 0.69 | 29427 | 292 | 13.2 |
|  | F | 189 | 1454 | 984 | 0.68 | 28893 | 252 | 13.6 |
|  | G | 210 | 1537 | 1096 | 0.71 | 28373 | 253 | 13.6 |
|  | H | 175 | 1314 | 788 | 0.60 | 27188 | 262 | 13.0 |
|  | I | 180 | 1407 | 932 | 0.66 | 30127 | 252 | 12.9 |
|  | J | 189 | 1367 | 987 | 0.72 | 30569 | 250 | 14.6 |
|  | K | 205 | 1384 | 982 | 0.71 | 28611 | 256 | 13.6 |
| 5 | L | 139 | 1176 | 916 | 0.78 | 44365 | 283 | 13.1 |
|  | M | 135 | 1224 | 982 | 0.80 | 51386 | 316 | 14.8 |
|  | N | 137 | 1315 | 1104 | 0.84 | 59109 | 313 | 13.6 |
|  | O | 117 | 1346 | 1166 | 0.87 | 70681 | 363 | 13.4 |
|  | P | 97 | 1292 | 1091 | 0.84 | 87285 | 300 | 15.1 |
|  | Q | 138 | 1269 | 1099 | 0.87 | 56330 | 354 | 14.6 |
|  | R | 100 | 1266 | 1112 | 0.88 | 86773 | 299 | 13.6 |
|  | S | 119 | 1245 | 1031 | 0.83 | 63347 | 294 | 14.4 |
|  | T | 92 | 1254 | 1073 | 0.86 | 91073 | 296 | 15.6 |
|  | U | 105 | 1283 | 1123 | 0.88 | 80687 | 323 | 14.7 |
|  | V | 90 | 1239 | 1118 | 0.90 | 102420 | 348 | 15.0 |

## References

1. Khodabukus A, Prabhu N, Wang J, Bursac N. In vitro Tissue-Engineered skeletal muscle models for studying muscle physiology and disease. Adv Healthc Mater. 2018;7(15):e1701498. doi: 10.1002/adhm.201701498.

2. Noë S, Corvelyn M, Willems S, Costamagna D, Aerts J-M, Van Campenhout A, Desloovere K. The Myotube Analyzer: how to assess myogenic features in muscle stem cells. Skeletal Muscle. 2022;12(1):12. doi: 10.1186/s13395-022-00297-6.

3. Brun A, Mougeot G, Denis P, Collin ML, Pouchin P, Montaurier C, et al. A new bio imagery user-friendly tool for automatic morphometry measurement on muscle cell cultures and histological sections. Scientific Reports. 2024;14(1):3108. doi: 10.1038/s41598-024-53658-0.

4. Park S, Kim MY, Jeong J, Yang S, Kim MS, Moon I. Quantitative analysis of the dexamethasone side effect on human-derived young and aged skeletal muscle by myotube and nuclei segmentation using deep learning. Bioinformatics. 2025;41(1):btae658. doi: 10.1093/bioinformatics/btae658.

5. Weisrock A, Wüst R, Olenic M, Lecomte-Grosbras P, Thorrez L. MyoFInDer: An AI-Based Tool for Myotube Fusion Index Determination. Tissue Engineering Part A. 2024;30(19-20):652–61. doi: 10.1089/ten.tea.2024.0049.

6. Lair B, Cazorla C, Lobeto A, Labour A, Couloutchy L, Laurens C, et al. MyoFuse is a fully AI-based workflow for automated quantification of skeletal muscle cell fusion in vitro. Scientific Reports. 2026;16(1):9387. doi: 10.1038/s41598-026-40047-y.

7. Boudreau RD, Bandara GC, Pathak S, Caliari SR. Aligned Basement Membrane-Modified Collagen Scaffolds for Skeletal Muscle Tissue Engineering. ACS Biomaterials Science & Engineering. 2026;12(12):7041–54. doi: 10.1021/acsbiomaterials.6c01253.

8. Exler D, Friederich N, Krüger M, Jbeily J, Vitacolonna M, Rudolf R, et al. Data Synthesis Improves 3D Myotube Instance Segmentation. Curr Dir Biomed Eng. 2026;12(1):131–4. doi: 10.1515/cdbme-2026-0134.

9. Stringer C, Wang T, Michaelos M, Pachitariu M. Cellpose: a generalist algorithm for cellular segmentation. Nature Methods. 2021;18(1):100–6. doi: 10.1038/s41592-020-01018-x.

10. Cutler KJ, Stringer C, Lo TW, Rappez L, Stroustrup N, Brook Peterson S, et al. Omnipose: a high-precision morphology-independent solution for bacterial cell segmentation. Nature Methods. 2022;19(11):1438–48. doi: 10.1038/s41592-022-01639-4.

11. Isensee F, Jaeger PF, Kohl SAA, Petersen J, Maier-Hein KH. nnU-Net: a self-configuring method for deep learning-based biomedical image segmentation. Nature Methods. 2021;18(2):203–11. doi: 10.1038/s41592-020-01008-z.

12. Isensee F, Rokuss M, Krämer L, Hamm B, Dreher K, Dinkelacker S, et al. nnInteractive: universal 3D segmentation from intuitive 2D prompts. 2026;arXiv: 2503.08373 [Preprint] doi: 10.48550/arXiv.2503.08373.

13. Chiu C-L, Clack N, the napari community. napari: a Python Multi-Dimensional Image Viewer Platform for the Research Community. Microscopy and Microanalysis. 2022;28(S1):1576–7. doi: 10.1017/S1431927622006328.

14. Yushkevich PA, Gao Y, Gerig G. ITK-SNAP: An interactive tool for semi-automatic segmentation of multi-modality biomedical images. 2016 38th Annual International Conference of the IEEE Engineering in Medicine and Biology Society (EMBC). 2016:3342-5. doi: 10.1109/EMBC.2016.7591443.

15. van der Walt S, Schönberger JL, Nunez-Iglesias J, Boulogne F, Warner JD, Yager N, et al. scikit-image: image processing in Python. PeerJ. 2014;2:e453. doi: 10.7717/peerj.453.

16. Schmidt U, Weigert M, Broaddus C, Myers G. Cell Detection with Star-Convex Polygons. Medical Image Computing and Computer Assisted Intervention – MICCAI 2018 Lecture Notes in Computer Science. 2018:265-73. doi: 10.1007/978-3-030-00934-2_30.

17. Weigert M, Schmidt U, Haase R, Sugawara K, Myers G. Star-convex Polyhedra for 3D Object Detection and Segmentation in Microscopy. 2020 IEEE Winter Conference on Applications of Computer Vision (WACV). 2020:3655-62. doi: 10.1109/WACV45572.2020.9093435.

18. Boergens KM, Berning M, Bocklisch T, Bräunlein D, Drawitsch F, Frohnhofen J, et al. webKnossos: efficient online 3D data annotation for connectomics. Nature Methods. 2017;14(7):691–4. doi: 10.1038/nmeth.4331.

19. Ahmadian S, Lindsey PJ, Ummelen M, Hopman A, van Zandvoort MAMJ, Smeets HJM, van Tienen FHJ. Fusion Between Control Mesoangioblasts and mtDNA-Mutant Myotubes Preserves Myotube Morphology and Mitochondrial Network Organization. International Journal of Molecular Sciences. 2026;27(3):1357. doi: 10.3390/ijms27031357.

20. Sheridan A, Nguyen TM, Deb D, Lee W-CA, Saalfeld S, Turaga SC, et al. Local shape descriptors for neuron segmentation. Nature Methods. 2023;20(2):295–303. doi: 10.1038/s41592-022-01711-z.

21. Franco Barranco D, Mohinta S, Muñoz-Barrutia A, Arganda-Carreras I. Representation matters: A systematic study of instance segmentation approaches in bioimage analysis. figshare. 2026. doi: 10.6084/m9.figshare.32782521.v1.

22. Bailoni A, Pape C, Hütsch N, Wolf S, Beier T, Kreshuk A, Hamprecht FA. GASP, a generalized framework for agglomerative clustering of signed graphs and its application to Instance Segmentation. 2022 IEEE/CVF Conference on Computer Vision and Pattern Recognition (CVPR). 2022:11635-45. doi: 10.1109/CVPR52688.2022.01135.

